# Synchrotron X-ray fluorescence correlated to native axonal imaging reveals developmental and iron exposure-dependent changes in axonal and dendritic elemental signatures

**DOI:** 10.64898/2026.12.18.775211

**Authors:** Chalermchai Pilapong, Aiyarin Kittilukana, Saw Kalayar Aye, Sineenat Sripattanakul, Ines Kelkoul, Murielle Salome, Hiram Castillo-Michel, Richard Ortega, Asuncion Carmona

**Affiliations:** Laboratory of BioMolecular Imaging, Molecular and Cellular Biology, Department of Radiologic Technology, Faculty of Associated Medical Sciences, Chiang Mai University, Chiang Mai, Thailand; University of Bordeaux, CNRS, LP2I Bordeaux, UMR 5797, Chemical Imaging and Speciation in Neuroscience, Gradignan, France; ESRF, Beamline ID21, The European Synchrotron, Grenoble, France

**Keywords:** Neurodevelopment, Iron, Axon, Dendrite, Elemental imaging, Synchrotron

## Abstract

Neurodevelopment involves axonal elongation, dendritic branching, and increasing structural complexity, requiring the acquisition and redistribution of essential elements. Iron (Fe) is critical for neuronal metabolism, yet its distribution between axonal and dendritic compartments during maturation remains poorly understood. The main objectives were to determine whether a distinct elemental chemical signature exists between axons and dendrites, particularly for iron (Fe), during neurodevelopment. Here, synchrotron X-ray fluorescence (SXRF) and fluorescence light microscopy (FLM) were combined to quantify Fe and other essential elements in axons and dendrites of cultured primary rat hippocampal neurons at two developmental stages (DIV3 and DIV7), under control conditions and after exposure to low (10 µM) or high (100 µM) extracellular Fe. The high spatial resolution and multielemental detection of SXRF enabled characterization of elemental distributions within individual axons and dendrites. An original experimental design using extracellular antibody labeling of axons allowed their identification by FLM while preserving native elemental distributions for quantitative SXRF imaging. Low Fe exposure revealed developmental-dependent Fe requirements, with increased uptake in more mature neurons, particularly in dendrites, whereas these differences were suppressed by high Fe exposure. Multielemental analysis revealed increased phosphorus, sulfur, potassium and calcium levels in both compartments during neurodevelopment, while zinc remained relatively stable; high Fe exposure attenuated these developmental changes. Correlation analysis showed Fe more frequently associated with other elements in dendrites than in axons, with patterns varying by developmental stage and Fe exposure. Principal component analysis identified Fe as an important contributor to multielemental variation between compartments. Elemental mapping revealed punctate Fe distribution throughout axons and dendrites, including en passant boutons and growth cones, suggesting Fe transport toward developing synaptic compartments. Together, these findings demonstrate that neuronal maturation involves developmental-specific changes in Fe content and multielemental relationships, highlighting the dynamic regulation of Fe distribution during neurodevelopment.

## 1. Introduction

Iron (Fe) is essential for neurodevelopment (McCann et al., 2020; Georgieff, 2023; Gao et al., 2025; Zhang et al., 2026). Clinical evidence indicates that maternal and early-life Fe deficiency can impair hippocampal development, resulting in abnormal hippocampal structure and lasting learning deficits in childhood and adulthood (Fretham et al., 2011; Tran et al., 2013; Basu et al., 2018). Conversely, neuroimaging studies have linked childhood brain Fe status to cognitive performance, including processing speed and general intellectual ability (Hect et al., 2018). At the same time, with the prevalence of childhood Fe-deficiency anaemia now below 10% in most developed countries, recommended Fe intakes may exceed physiological needs, and early Fe overexposure has been associated with adverse health outcomes later in life (Hare et al., 2018).

Developing neurons have a high Fe requirement to meet the metabolic and structural demands of maturation. Fe-dependent mitochondrial processes supply the energy needed for neuronal development, and adequate Fe availability is required for normal axonal and dendritic growth (Bastian et al., 2016, 2019; Mendez et al., 2026). Developing neurons must therefore acquire sufficient Fe and distribute it appropriately among intracellular compartments while preventing Fe-mediated toxicity.

Yet Fe is a double-edged sword in neurons: while deficiency impairs development, excessive extracellular Fe can saturate storage and sequestration mechanisms, enlarging the labile Fe pool and driving oxidative stress and loss of viability (Baringer et al., 2023; Sgalletta et al., 2026). Neuronal Fe handling must therefore operate within a narrow range, raising the question of how developing axons and dendrites respond across this range of extracellular Fe availability.

As neurons mature, their morphology changes substantially, with axonal elongation, dendritic branching, and increasing synaptic complexity. The spatial requirements for Fe may therefore evolve during maturation. Fe acquired and metabolized primarily in the soma may need to be redistributed to distal axonal and dendritic compartments to support local demands for mitochondrial activity, cytoskeletal remodelling, membrane synthesis, and synaptic function (Wang et al., 2019; Kittilukkana et al., 2025; Zhang et al., 2026). This redistribution may be particularly important because axons and dendrites can extend over considerable distances from the soma and have distinct functional specializations. However, the mechanisms governing Fe acquisition and redistribution within developing neuronal processes remain poorly understood, and the spatial organization of Fe along developing axons and dendrites has yet to be characterized.

Synchrotron X-ray fluorescence (SXRF) imaging has emerged as a powerful approach for investigating metal homeostasis in neuroscience. SXRF enables simultaneous elemental mapping and quantitative assessment of biologically relevant elements, including Fe, copper (Cu), zinc (Zn), manganese (Mn), calcium (Ca), potassium (K), phosphorus (P), and sulphur (S), with subcellular spatial resolution (Decelle et al., 2020). Rather than examining a single element in isolation, SXRF provides a multidimensional, quantitative elemental fingerprint of individual neuronal compartments. SXRF can also be combined with fluorescence light microscopy (FLM) to correlate elemental distributions with the cellular structures and molecular machinery involved in elemental acquisition, trafficking, storage, and utilization (Carmona et al., 2022; Ortega et al., 2022, 2024; Kittilukkana et al., 2025; Kelkoul et al., 2025, 2026; Karpov et al., 2026).

In the present study, we investigated whether neuronal maturation alters the quantity and spatial distribution of Fe in the axons and dendrites of developing hippocampal neurons under control conditions and after exposure to low (10 µM) or high (100 µM) ferrous ammonium sulfate (FAS). Using SXRF, we quantified and mapped Fe together with P, S, K, Ca, and Zn, evaluated correlations between Fe and these elements to identify potential associations with the elemental environment of neuronal processes, and performed multielemental mapping to characterize their spatial organization within axonal and dendritic compartments. Collectively, this approach was designed to determine whether neuronal maturation is accompanied by changes in Fe accumulation and spatial distribution within neuronal processes, and to provide a broader elemental perspective on the biology of developing axons and dendrites.

## 2. Methods

### 2.1 Reagents

PLL, poly-L-lysine (P2636, Sigma-Aldrich), was prepared in 0.1 M borate buffer (B6768, Sigma-Aldrich). NB: Neurobasal culture medium (12349015, Gibco). GlutaMAX (35050038, Gibco). B-27 Plus (A3582801, Gibco). NBB27: consisting of Neurobasal culture medium supplemented with GlutaMAX and B-27 Plus. AraC: cytosine β-D-arabinofuranoside hydrochloride (C1768, Sigma-Aldrich). FAS: ferrous ammonium sulfate hexahydrate (F8884, Sigma-Aldrich). LysoTracker Red (L7528, Invitrogen). Anti-Pan-Neurofascin: Red Extracellular Anti-Pan-Neurofascin antibody FL490 conjugate (A12/18, Antibodies Inc.). Tyrode’s solution consisted of D-glucose (1 mM), NaCl (135 mM), KCl (5 mM), MgCl₂•6H₂O (0.4 mM), CaCl₂•6H₂O (1.8 mM), and HEPES (20 mM), all purchased from Sigma-Aldrich (G5767, S5886, P9333, M9272, C7902, H3375). Ultrapure water: Ultra Trace Elemental Analysis Grade (S020901TFIL61, Fisher Chemical™). Ammonium acetate (431311, Sigma-Aldrich). Ultra-absorbent filter paper (47000, 595, Ted Pella).

### 2.2. Cell culture and Fe exposure

Neurons were cultured on silicon nitride membranes (Si₃N₄, Silson, UK), a substrate compatible with SXRF analysis (Bissardon et al., 2017; Domart et al., 2020; Ortega et al., 2022). Si₃N₄ membranes featured a central square window (500 nm thick, 1.5 mm side length) surrounded by a silicon frame (200 µm thick, 5 mm side length). Additionally, membranes contain a small reference square (0.5 mm side length) positioned in one corner to facilitate correlative imaging by registering the coordinates of cells of interest relative to this landmark (Domart et al., 2020).

Following our recently published protocol (Kelkoul et al., 2026b), membranes were sterilized the day before seeding by immersion in absolute ethanol for 2 h, washed twice with sterile ultra trace elemental analysis grade water, and dried for 2 h under a laminar flow hood. The membranes were then coated with 1 mg/mL PLL for 2.5 h at 37°C, washed twice with NB medium, and kept submerged in NBB27 culture medium until use to prevent PLL crystallization.

Embryonic primary hippocampal neurons from E18 Sprague-Dawley rats were used. Dissociated hippocampal neurons were seeded onto the PLL-coated membranes at a density of 14,000 cells/cm² in equilibrated Neurobasal medium supplemented with GlutaMAX and B-27 Plus (NBB27) and cultured in a to the CO_2_ incubator at 37°C. Two hours after seeding, membranes were gently transferred to a 60-mm Petri dishes containing an astrocyte feeder layer and 5 mL of NBB27, and returned to the incubator. At DIV3, a subset of samples was processed for FLM to enable axon identification and prepared for SXRF analysis, as detailed in the subsequent sections. The remaining cultures were treated with 2 µM AraC to inhibit astrocyte proliferation and maintained until DIV7, when they were processed for FLM and SXRF.

For Fe treatment, a solution of ferrous ammonium sulfate hexahydrate (FAS) was prepared. At the desired DIV, the culture medium was replaced with fresh, equilibrated NBB27 medium containing the FAS final concentration of 0, 10, or 100 µM. The neurons were then incubated for 1.5 h before confocal live-cell imaging.

### 2.3 Fluorescence light microscopy and axon identification

Following Fe exposure, samples were washed twice with equilibrated Tyrode’s solution (pH 7.4, 240 mOsm, prepared in ultra trace elemental analysis grade water, matching the culture medium) to remove extracellular Fe. Samples were then incubated for 30 min with 75 nM LysoTracker to label lysosomes and for 15 min with a 1:150 dilution of Anti-Pan-Neurofascin antibody to label axons. After fluorescent labelling, samples were washed again with equilibrated Tyrode’s solution to remove residual reagents and imaging was performed in equilibrated Tyrode’s solution.

Confocal microscopy was performed on a Leica SP8 WLL2 system (inverted DMI6000 stand; Leica Microsystems, Mannheim, Germany), equipped with a pulsed white-light laser (WLL2, tunable excitation 470-670 nm, 1 nm increments). Excitation wavelength was set to 488 nm for axon labelling and 577 nm for lysosome visualization, using an HCX Plan Apo CS2 63× oil-immersion objective (NA 1.40). Emission was collected on two internal hybrid detectors set to 498–549 nm for axons and 587–636 nm for lysosome and cell tracking.

For each sample, the coordinates of the neurons of interest were recorded relative to the landmark on the silicon nitride membrane (Domart et al., 2020; Kelkoul et al., 2026b). After sample processing for SXRF (see next section), the membranes were re-imaged by optical microscopy to confirm the position, orientation, and morphological preservation of the selected neurons. Overlaying confocal and optical images enabled axon and dendrite identification in each neuron prior to SXRF analysis.

### 2.4 Sample preparation for synchrotron X-ray fluorescence

Following live-cell confocal imaging, samples were cryo-processed to preserve both the native elemental composition and the cellular morphology, as described in a previous publication (Kelkoul et al., 2026b). Si_3_N_4_ membranes were rapidly rinsed with ammonium acetate solution (pH 7.4, 240 mOsm, prepared in ultra trace elemental analysis grade water) to remove the extracellular inorganic salts from the culture medium, then transferred to a Vitrobot Mark IV system (FEI, USA), where excess ammonium acetate solution was blotted automatically (blotting parameters: 3 s, force 2, two blots) using ashless, ultra-absorbent filter paper. The membranes were then vitrified by automatic plunging into liquid ethane cooled with liquid nitrogen. Subsequently, the samples were freeze-dried at −75°C for 48 h under primary vacuum (Christ Alpha 2-4 LD Plus freeze-dryer) then gradually warmed to room temperature under vacuum over 5 h. After, the vacuum was released, and dry air from desiccant silica beads was allowed to flow. Finally, the samples were imaged by brightfield light microscopy to relocate the neurons previously imaged by confocal microscopy, enabling axon identification. Samples were stored in a desiccant cabinet at room temperature until SXRF analysis.

### 2.5 Synchrotron X-ray fluorescence quantitative imaging

SXRF imaging was conducted at the ID21 beamline of the European Synchrotron Radiation Facility (ESRF, Grenoble, France) using the nanoscope setup. Analyses were performed during synchrotron session LS-3288. A monochromatic (Si111 double crystal monochromator) X-ray beam of energy 10.2 keV was focused using a Kirkpatrick-Baez mirror system to a spot size of 167 × 151 nm, delivering a flux of 9.9 × 10¹⁰ photons/s. Samples were raster-scanned with a step size of 200 x 200 nm and a dwell time of 50 ms per pixel.

X-ray fluorescence signal was collected in vacuum using 2 x 5-element array silicon drift detectors (Miriron Canberra, Belgium) positioned at 90° to the incident beam and 16° to the sample surface on each side (500 mm^2^ total active area). Summed spectra were fitted using PyMCA library (Solé et al., 2007), normalized by incoming beam intensity, and calibrated against a thin-film XRF standard (AXO Dresden GmbH, Germany). The resulting areal mass density maps (ng/mm^2^) of the detected elements were exported as 32-bit TIFF images.

### 2.6 Correlative imaging

To ensure precise identification of neuronal sub-compartments, brightfield images of cryo-fixed samples were superimposed with live-cell fluorescence images targeting Anti-Pan-Neurofascin, an axon-specific marker, enabling accurate micro-coordinate tracking of axonal regions prior to SXRF elemental analysis. These target regions were then mapped by SXRF to generate high-resolution elemental distribution for P, S, K, Ca, Fe and Zn. By cross-referencing these elemental distribution maps with the superimposed optical/FLM overlays, individual neuronal processes were classified as either axons or dendrites. Finally, using FIJI software (Schindelin et al., 2012), regions of interest (ROIs) corresponding to each compartment (axons, dendrites, and cell-free background areas for baseline normalization) were manually delineated to extract the mean elemental intensities (ng/mm²) and compare the content across regions. The correlative imaging approach and data extraction pipeline is shown in Figure 1.

**FIGURE 1:**
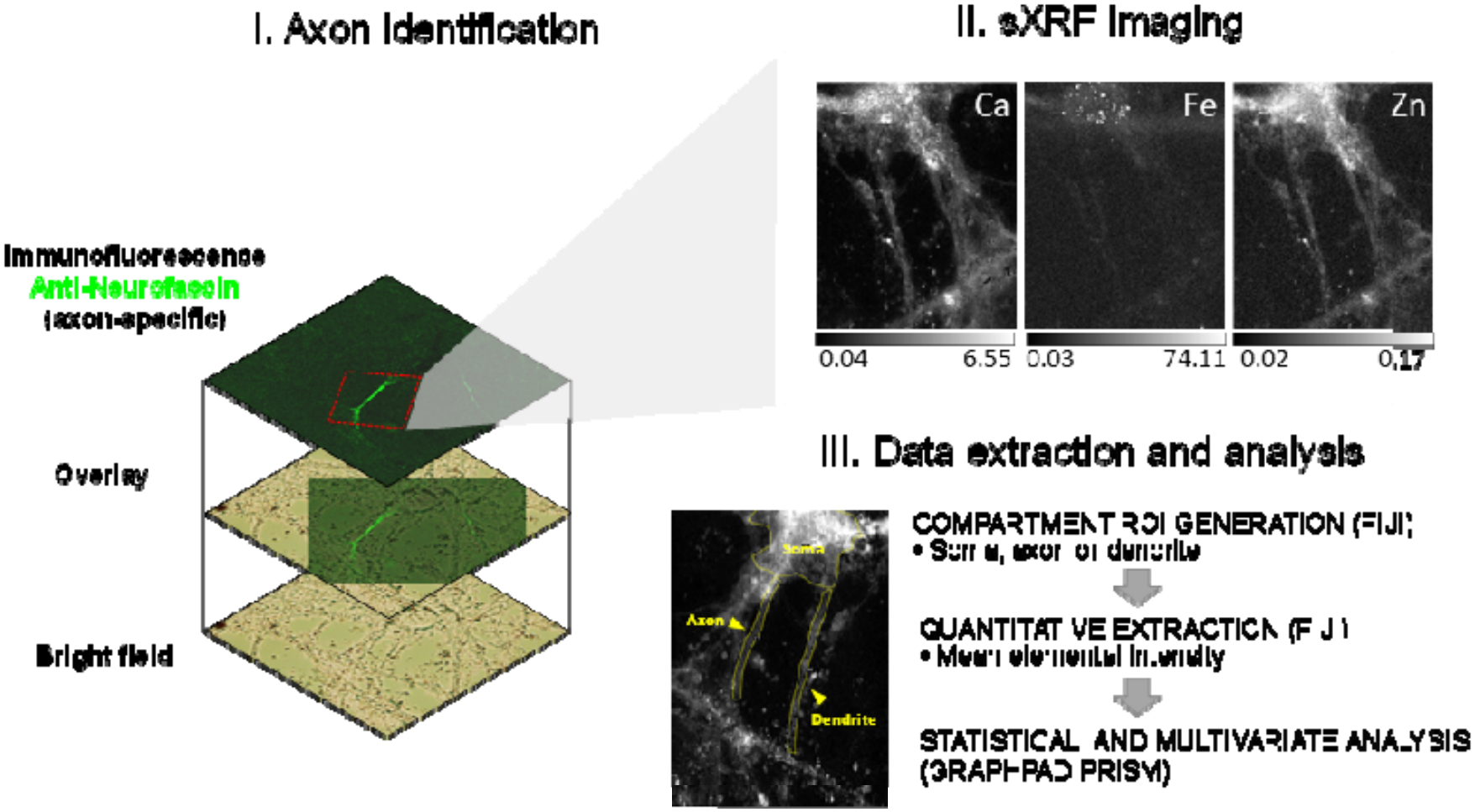
Correlative imaging approach for axon and dendrites identification in single neurons. (I) Axon identification: live-cell immunofluorescence images of anti-Pan-Neurofascin (axon-specific marker, green) was superimposed with brightfield images of cryo-fixed samples to precisely locate the axonal regions of interest for each neuron. (II) SXRF imaging: high-resolution elemental maps of P, K, Zn, S, Ca, and Fe were acquired at the ID21 beamline (ESRF) for each region of interest (ROI). (III) Data extraction and analysis: neuronal compartments (axon; dendrite) were manually delineated as ROIs in FIJI (circled in yellow), together with cell-free background areas for baseline normalization. Mean elemental intensities (ng/mm²) were extracted from each ROI and exported to GraphPad Prism for statistical and multivariate analyses.

### 2.7 Data analysis

A total of 69 neurons were analyzed across all experimental conditions, corresponding to 162 neuronal compartments (55 axons and 107 dendrites). Individual compartments were treated as sampling units, with neuron identity included as a random effect to account for non-independence. Box plots were prepared in GraphPad Prism version 8.4 (GraphPad Software, San Diego, Ca, USA), which was also used for outlier detection with the ROUT method (Q = 0.1%). Statistical analyses were performed in R version 2026 (R Core Team, R Foundation for Statistical Computing, Vienna, Austria) using RStudio version 2026.10.1 (PositSoftware, PBC, Boston, MA, USA) and the lme4 (version 2.1.0) (Bates 2015), lmerTest (version 3.2.1) (Kuznetsova 2017) and emmeans (version 2.0.5) (Lenth 2026). For each element, a linear mixed-effects model was fitted on log-transformed values, with compartment, Fe exposure and developmental stage as fixed effects (including all interactions), and random intercepts for neuron and neuron × compartment. Type III ANOVA with Satterthwaite’s degrees of freedom was used to test fixed effects. Post-hoc comparisons were performed with estimated marginal means (emmeans) on the response scale, with Tukey adjustment for multiple comparisons within each family. Statistical details are provided in Supplementary Data.

## 3. Results

### 3.1 Fe quantification in axons and dendrites at different stages of neurodevelopment and following Fe exposure

Fe was quantified in axons and dendrites of hippocampal neurons at two maturation stages (DIV3 and DIV7) under three Fe exposure conditions: control (0 µM Fe), low exposure (10 µM Fe), and high exposure (100 µM Fe). A total of 69 neurons were analyzed by SXRF, corresponding to 162 neuronal compartments (Figure 2). Under control conditions, Fe content was similar in axons and dendrites and did not differ at either DIV3 or DIV7. After 10 µM Fe exposure, Fe content was still similar between axons and dendrites but increased in both compartments at DIV7 compared to DIV3, with a 2-fold increase in axons (p=0.0074), and a 3.5-fold increase in dendrites (p<0.0001). After 100 µM Fe exposure, Fe content was comparable between axons and dendrites at both developmental stages. Overall, mean Fe content scaled up linearly with extracellular Fe concentration, ∼0.01 ng/mm² in controls, ∼0.1 ng/mm² at 10 µM Fe exposure, and ∼1 ng/mm² at 100 µM Fe exposure.

**FIGURE 2:**
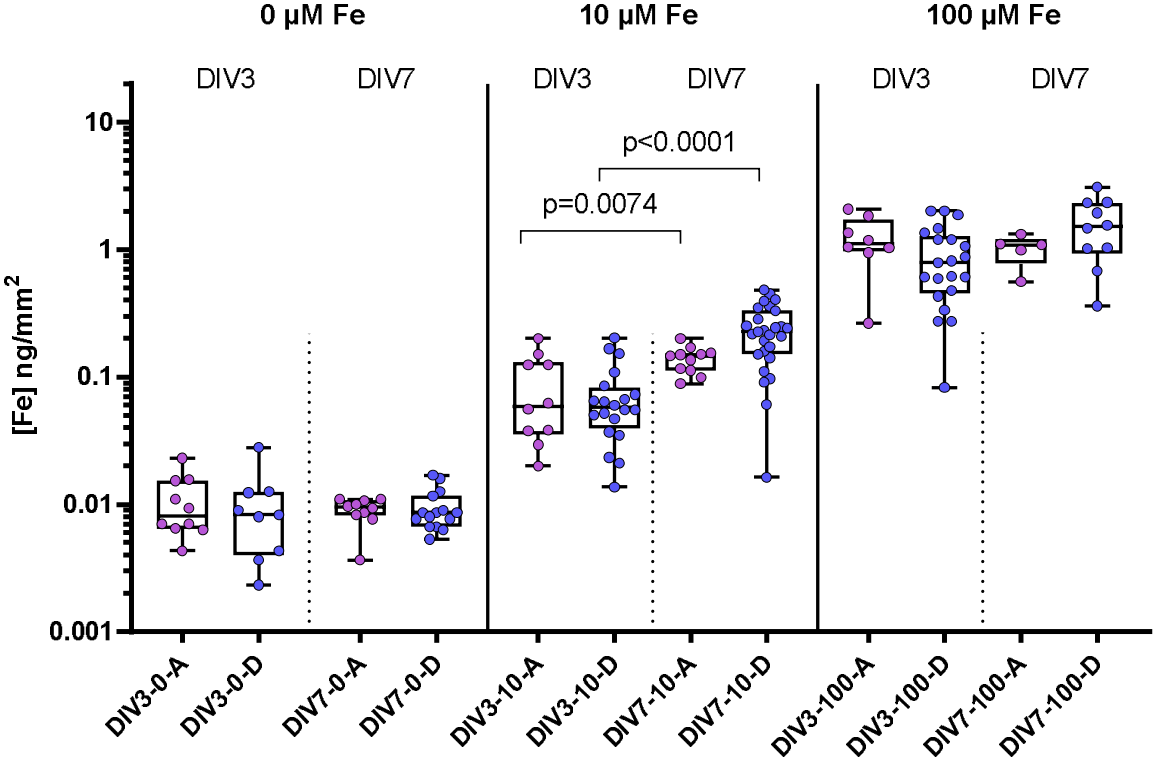
Fe content was quantified in axons (magenta) and dendrites (blue) of hippocampal neurons at DIV3 and DIV7 following exposure to 0 µM Fe (control), 10 µM Fe (low exposure), or 100 µM Fe (high exposure). Y-axis is on logarithmic scale to facilitate visualization and comparison across conditions. Box plots represent the Fe content expressed as areal mass density (ng/mm^2^), showing median and interquartile range (IQR with individual data points overlaid). Each point corresponds to one measured compartment. A total of 69 neurons, including 162 compartments (55 axons and 107 dendrites), were analyzed across all conditions. The numbers (n) of analyses per condition (DIV/Fe content/A=axon or D=dendrite) were: DIV3/0/A, n = 10; DIV3/0/D, n = 9; DIV7/0/A, n = 10; DIV7/0/D, n = 15; DIV3/10/A, n = 10; DIV3/10/D, n = 20; DIV7/10/A, n = 11; DIV7/10/D, n = 27; DIV3/100/A, n = 8; DIV3/100/D, n = 21; DIV7/100/A, n = 5; DIV7/100/D, n = 10. Statistical significance was assessed by linear mixed-effects models on log-transformed data, followed by post-hoc emmeans comparisons with Tukey adjustment.

### 3.2 Quantification of essential elements in axons and dendrites at different stages of neurodevelopment and following Fe exposure

The elemental composition of essential elements, P, S, K, Ca, and Zn, was also quantified in axons and dendrites (Figure 3). Under control conditions, at both DIV3 and DIV7, P, S, K, Ca and Zn contents were comparable between axons and dendrites. However, P, S, and Ca were significantly higher at DIV7 than at DIV3 in both compartments with respective increases for P of 2-fold in both axons (p=0.0035), and dendrites (p=0.0026) (Figure 3A); for S of 1.5-fold in both axons (p=0.0328) and dendrites (p=0.0101) (Figure 3B); for Ca of 8.5-fold in axons (p<0.0001) and 11.5-fold in dendrites (p<0.0001) (Figure 3D), while K and Zn remained unchanged (Figure 3C and 3E). After 10 µM Fe exposure, at DIV7, a higher content in dendrites vs axons was observed for P of 1.5-fold (p=0.0348) (Figure 3A); for S of 1.5-fold (p=0.0151) (Figure 3B); for K of 1.5-fold (p=0.0226) (Figure 3C); and for Ca of 1.5-fold (p=0.033) (Figure 3D). Zn contents were comparable between axons and dendrites (Figure 3D). A higher content in dendrites vs axons was observed for S and Ca at DIV7 (Figure 3B and 3D). When comparing DIV7 and DIV3, higher axonal content was measured for S of 2-fold (p=0.0016) (Figure 3B), and Ca of 8.5-fold (p<0.0001) (Figure 3D), while higher dendritic content was found for all the elements, for P of 2-fold (p<0.0001) (Figure 3A), for S of 3.3-fold (p<0.0001) (Figure 3C), for K of 1.8-fold (p<0.0063) (Figure 3C), for Ca of 15-fold (p<0.0001) (Figure 3D), and for Zn of 1.5-fold (p=0.0285) (Figure 3E). After 100 µM Fe exposure, developmental and compartment-specific differences observed at 0 and 10 µM Fe exposure were no longer apparent. The only notable exception was K, which decreased markedly at DIV7 compared with DIV3 in both axons (p=0.0007) and dendrites (p<0.0001) (Figure 3C).

**FIGURE 3:**
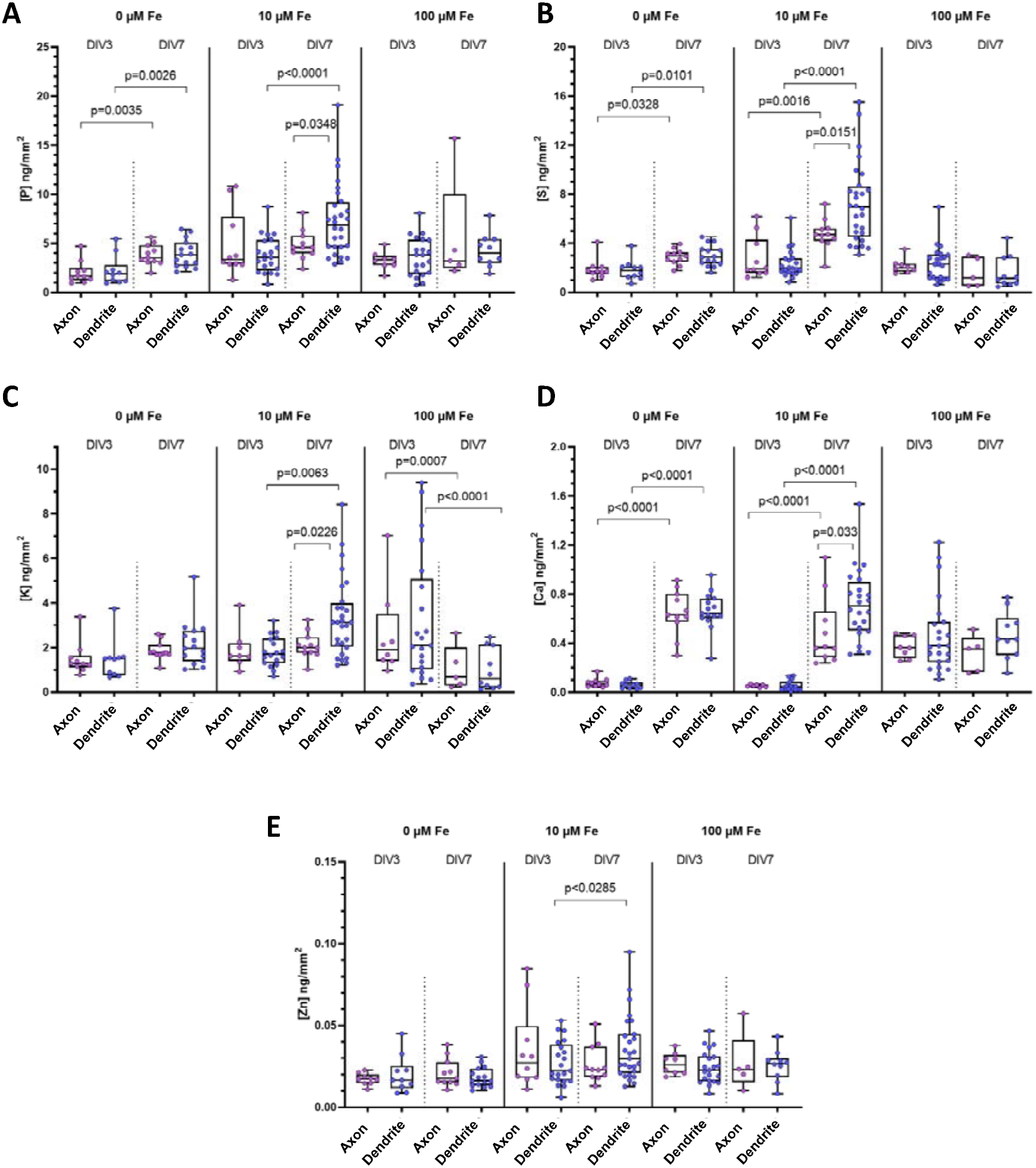
Elemental composition of essential elements P, S, K, Ca and Zn, in axons and dendrites at different developmental stages and Fe exposure conditions. Box plot represents the elemental content expressed as areal mass density (ng/mm^2^), showing the median and the interquartile range (IQR), with the individual data points overlaid. A total of 69 neurons, including 162 compartments (55 axons and 107 dendrites) were analyzed across all conditions. The numbers (n) of analyses per condition (DIV/Fe content/A=axon or D=dendrite) were for **A)** Phosphorus (P): DIV3/0/A = 10, DIV3/0/D = 10, DIV7/0/A = 11, DIV7/0/D = 15, DIV3/10/A = 10, DIV3/10/D = 21, DIV7/10/A = 11, DIV7/10/D = 28, DIV3/100/A = 8, DIV3/100/D = 21, DIV7/100/A = 5, DIV7/100/D = 10. **B)** for Sulphur (S): DIV3/0/A = 10, DIV3/0/D = 10, DIV7/0/A = 11, DIV7/0/D = 15, DIV3/10/A = 10, DIV3/10/D = 21, DIV7/10/A = 11, DIV7/10/D = 28, DIV3/100/A = 8, DIV3/100/D = 22, DIV7/100/A = 5, DIV7/100/D = 10. **C)** For Potassium (K): DIV3/0/A = 10, DIV3/0/D = 10, DIV7/0/A = 11, DIV7/0/D = 15, DIV3/10/A = 8, DIV3/10/D = 18, DIV7/10/A = 11, DIV7/10/D = 28, DIV3/100/A = 8, DIV3/100/D = 21, DIV7/100/A = 5, DIV7/100/D = 10. **D)** For Calcium (Ca): DIV3/0/A = 10, DIV3/0/D = 10, DIV7/0/A = 11, DIV7/0/D = 15, DIV3/10/A = 7, DIV3/10/D = 19, DIV7/10/A = 10, DIV7/10/D = 24, DIV3/100/A = 8, DIV3/100/D = 23, DIV7/100/A = 5, DIV7/100/D = 10. **E)** For Zinc (Zn): DIV3/0/A = 9, DIV3/0/D = 10, DIV7/0/A = 11, DIV7/0/D = 15, DIV3/10/A = 10, DIV3/10/D = 21, DIV7/10/A = 11, DIV7/10/D = 27, DIV3/100/A = 8, DIV3/100/D = 21, DIV7/100/A = 5, DIV7/100/D = 10. Statistical significance was assessed by linear mixed-effects models on log-transformed data, followed by post-hoc emmeans comparisons with Tukey adjustment.

### 3.3 Correlation matrix analysis and PCA analysis of elemental quantification

To assess the associations between Fe and other chemical elements, Spearman correlation matrices were computed between Fe and each element (P, S, K, Ca, and Zn for each compartment, DIV and Fe condition (Figure 4A). In dendrites, significant positive correlations between Fe and most of elements were observed at both DIV3 and DIV7, under control conditions as well as after Fe exposure, with the strongest correlation at 10 µM Fe exposure at DIV7 (Figure 4A). In axons, significant positive Fe correlations were mostly restricted to DIV3. Notably, Fe-Ca correlated under control conditions, while Fe-P, Fe-S, Fe-K and Fe-Zn correlated after 10 µM Fe exposure.

**FIGURE 4:**
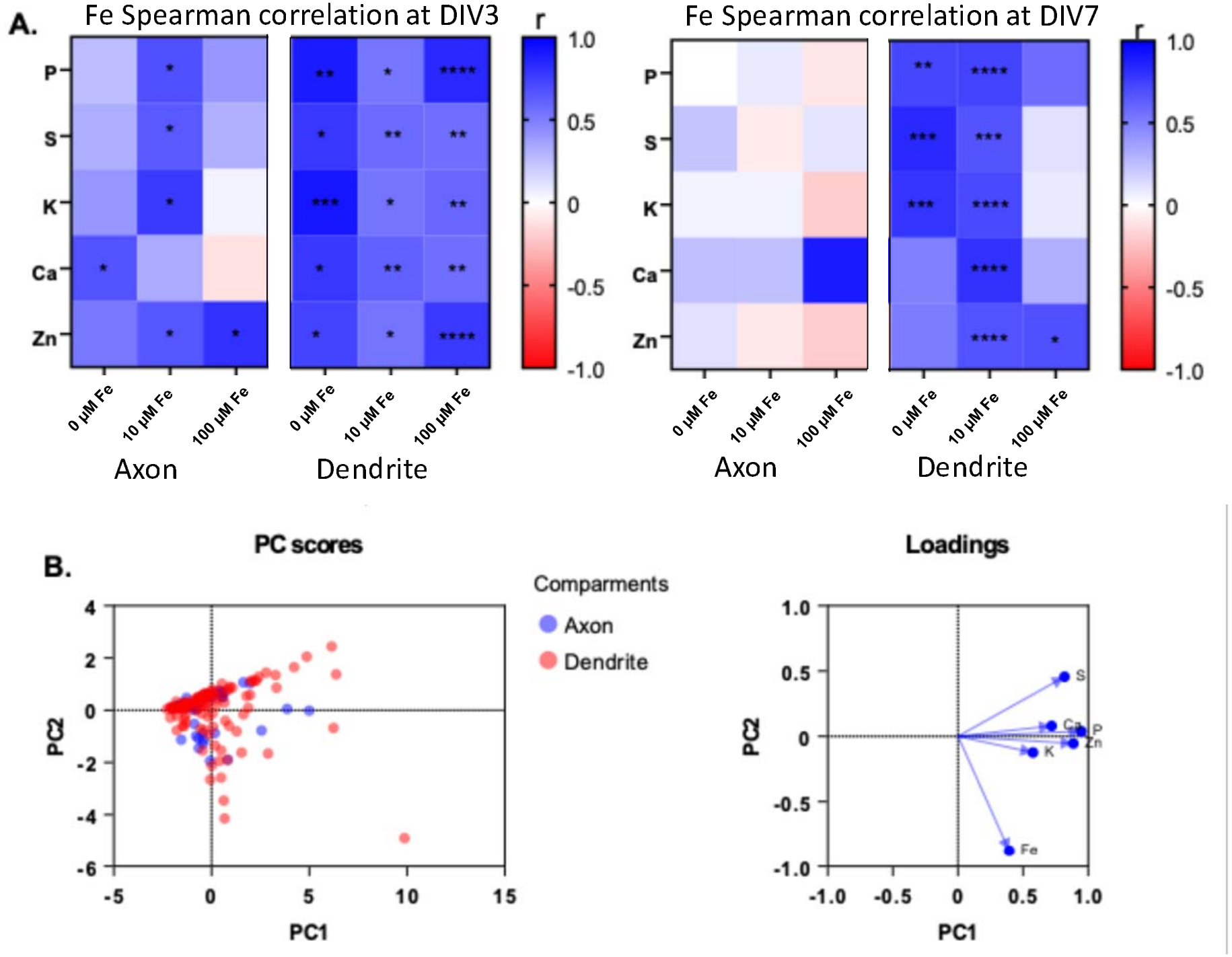
Fe-associated multielemental correlations and multivariate elemental profiles of neuronal processes. A) Correlation matrix analysis of Fe with other elements in neuronal compartments at DIV3 and DIV7. Spearman correlation analysis was performed to assess the associations between Fe and selected elements (P, S, K, Ca, and Zn) in axonal and dendritic regions at DIV3 and DIV7 under control and Fe exposure conditions (10 and 100 µM). Heatmaps represent Spearman correlation coefficients (r), with positive correlations shown in blue and negative correlations shown in red. Statistical significance is indicated as follows: *p < 0.05, **p < 0.01, ***p < 0.001, and ****p < 0.0001. B) Principal component analysis (PCA) of the elemental composition of neuronal axons and dendrites. PCA was performed using an eigenvalue threshold >1 (Kaiser criterion). The score plot (left) shows the distribution of individual SXRF measurements according to the first two principal components (PC1 and PC2), with axonal regions shown in blue and dendritic regions shown in red. The loading plot (right) illustrates the contribution of individual elemental variables to PC1 and PC2. The direction and magnitude of each loading vector indicate the direction and relative contribution of each element to the multivariate variation, respectively. Elements with loadings oriented in similar directions exhibit positive associations, whereas elements oriented in opposite directions show contrasting contributions to the corresponding principal components.

Principal component analysis (PCA) was performed to assess the spatial variance of neuronal processes and the contribution of individual elements based on multielement SXRF quantification. The PCA score plot (Figure 4B, left) showed that dendritic data points spread mainly along positive PC1 region with heterogeneous PC2 values, whereas axonal analyses were less dispersed. In the loading plot (Figure 4B, right), P, K, Ca and Zn contributed mainly to PC1, while Fe and S drove PC2 in opposite directions, indicating that Fe and S vary independently of the other elements.

### 3.4 Elemental mapping

SXRF quantitative imaging was performed in order not only to quantify elemental contents, but also to reveal their spatial distribution within axons and dendrites. Figures 5 and 6 illustrate the elemental distribution in primary neurons at DIV7, under control conditions and following exposure to 10 µM Fe concentration, respectively. At this neurodevelopmental stage, a well-developed dendritic network is clearly evident, reflecting the advanced neuron maturation. The axons were identified by live-cell confocal microscopy imaging of Neurofascin and superimposition with SXRF maps. Specifically, axons are labelled in green (Figure 5A and Figure 6A) and are indicated by white arrows. Under control conditions (Figure 5), Fe appears as high-intensity puncta within the soma, and as lower-intensity puncta in axons and dendrites, superimposed on a diffuse, low-intensity homogeneous distribution across the entire cell.

**FIGURE 5:**
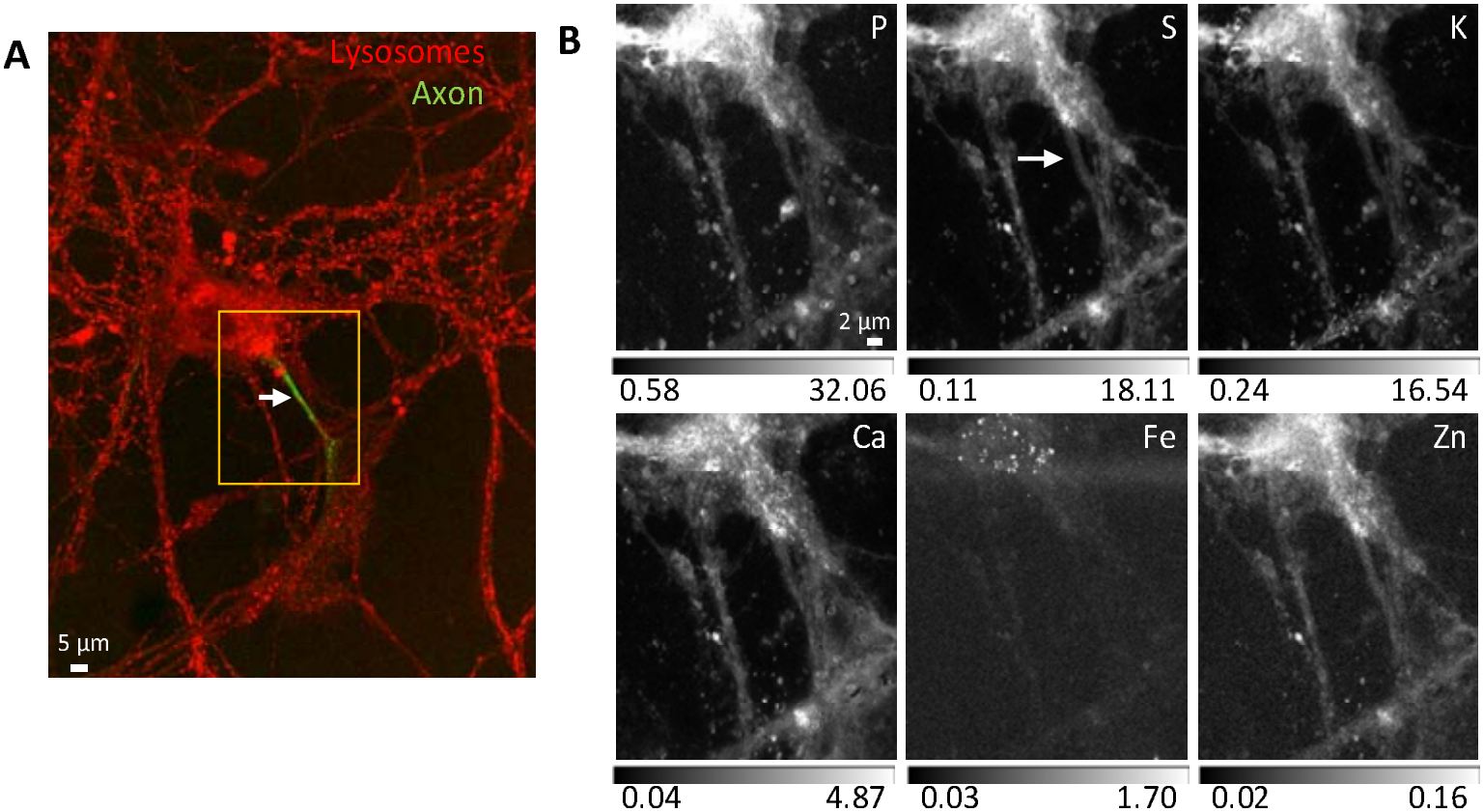
Representative example of elemental distribution in a primary rat hippocampal neuron at DIV7, in control condition. A) Confocal live-cell fluorescence microscopy of lysosomes (red) and axon (green). The yellow square highlights the region imaged by SXRF. Scale bar 5 µm. B) SXRF elemental maps of the region framed in A (scan area of 40 x 49 µm at 200 nm/pixel and 50 ms/pixel integration time). The white arrow shows the axon identified by images superimposition. The grey scale bars indicate the elemental areal mass (ng/mm^2^) for each element, as shown below each map. Scale bar, 2 µm.

**FIGURE 6:**
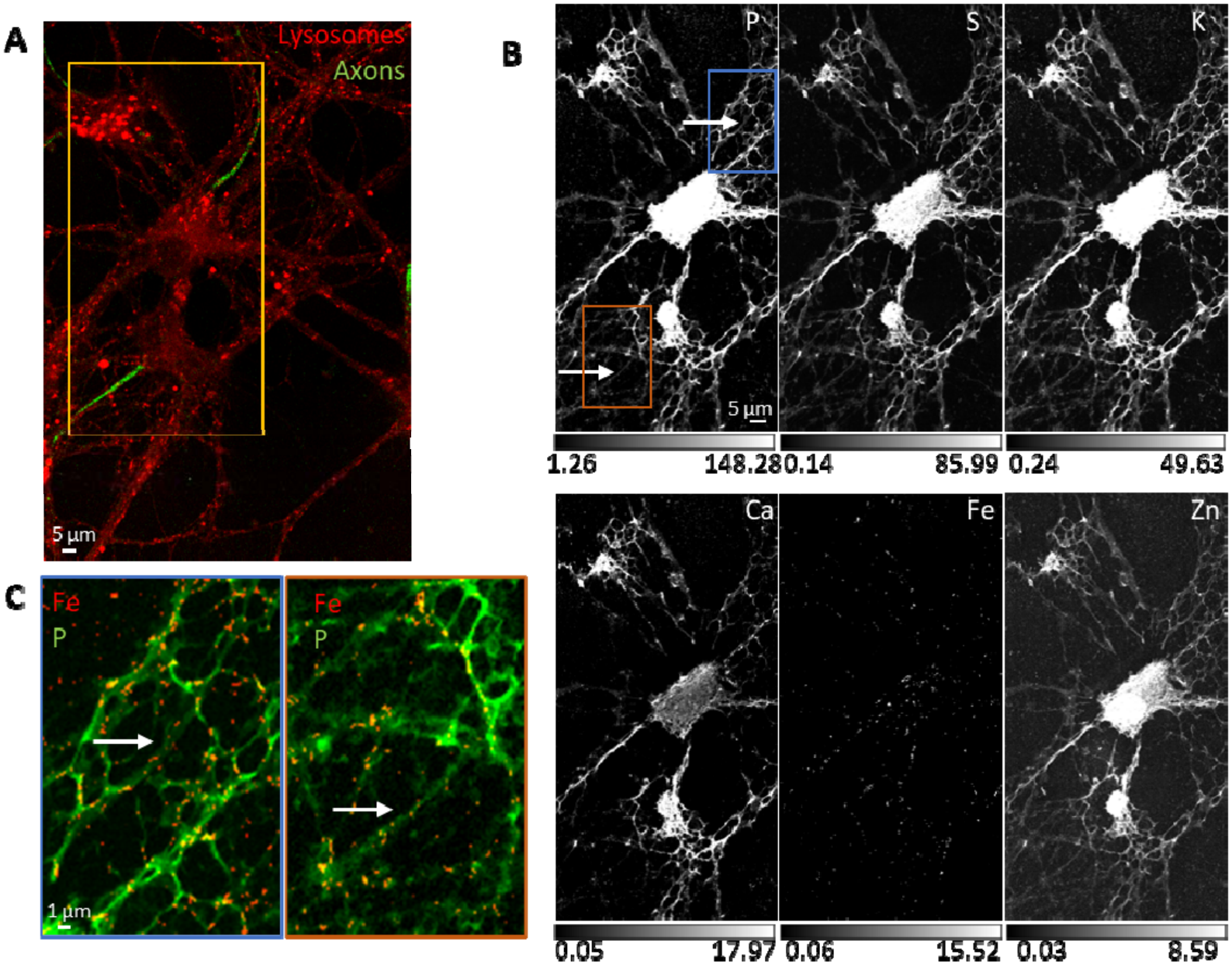
Representative example of elemental distributions in a primary rat hippocampal neuron at DIV7, exposed to low Fe (10 µM). A) Confocal live-cell fluorescence microscopy of lysosomes (red) and axons (green). The yellow square highlights the region imaged by SXRF. Scale bar 5 µm. (B) SXRF maps of the region framed in A (scan area of 128 x 66 µm at 200 nm/pixel and 50 ms/pixel integration time). The white arrows show the axons identified by images superimposition. The grey scale bars indicate the elemental areal mass (ng/mm^2^) for each element. Scale bar, 5 µm. (C) Magnified views of the subregions highlighted with squares in B), showing the distribution of P (green) and Fe (red). The white arrows indicate the axon. Scale bar, 1 µm.

In contrast, following exposure to low Fe (Figure 6), the distribution pattern is markedly different, Fe exhibits an intense punctate distribution not only in the soma but also in the axons and dendrites. Figure 6C provides a merged image of Fe (red) and phosphorus (green) in a magnified view of the 2 axonal regions (yellow square in Figure 6B), highlighting the presence of Fe puncta within the identified axons (white arrows) and in the surrounding dendrites.

Figure 7 illustrates the elemental distribution in a primary neuron at DIV3 exposed to 100 µM of Fe. The axon was identified by live labelling of Neurofascin, and exhibited characteristic features of developing axons based on its greater length and the presence of *en passant* boutons. Fe exhibited a punctate distribution throughout the neuron, including the axon, dendrites, and soma (Figure 7A). Figure 7B shows a magnified view of the axonal region, highlighting two *en passant* boutons. Fe was distributed as puncta along the axon (blue arrows) and within the boutons (red arrows). Figure 7C provides a magnified view of the dendritic region, showing three dendritic processes and two growth cones, with Fe distributed as puncta along the dendrites (blue arrows) and within the growth cones (red arrows).

**FIGURE 7:**
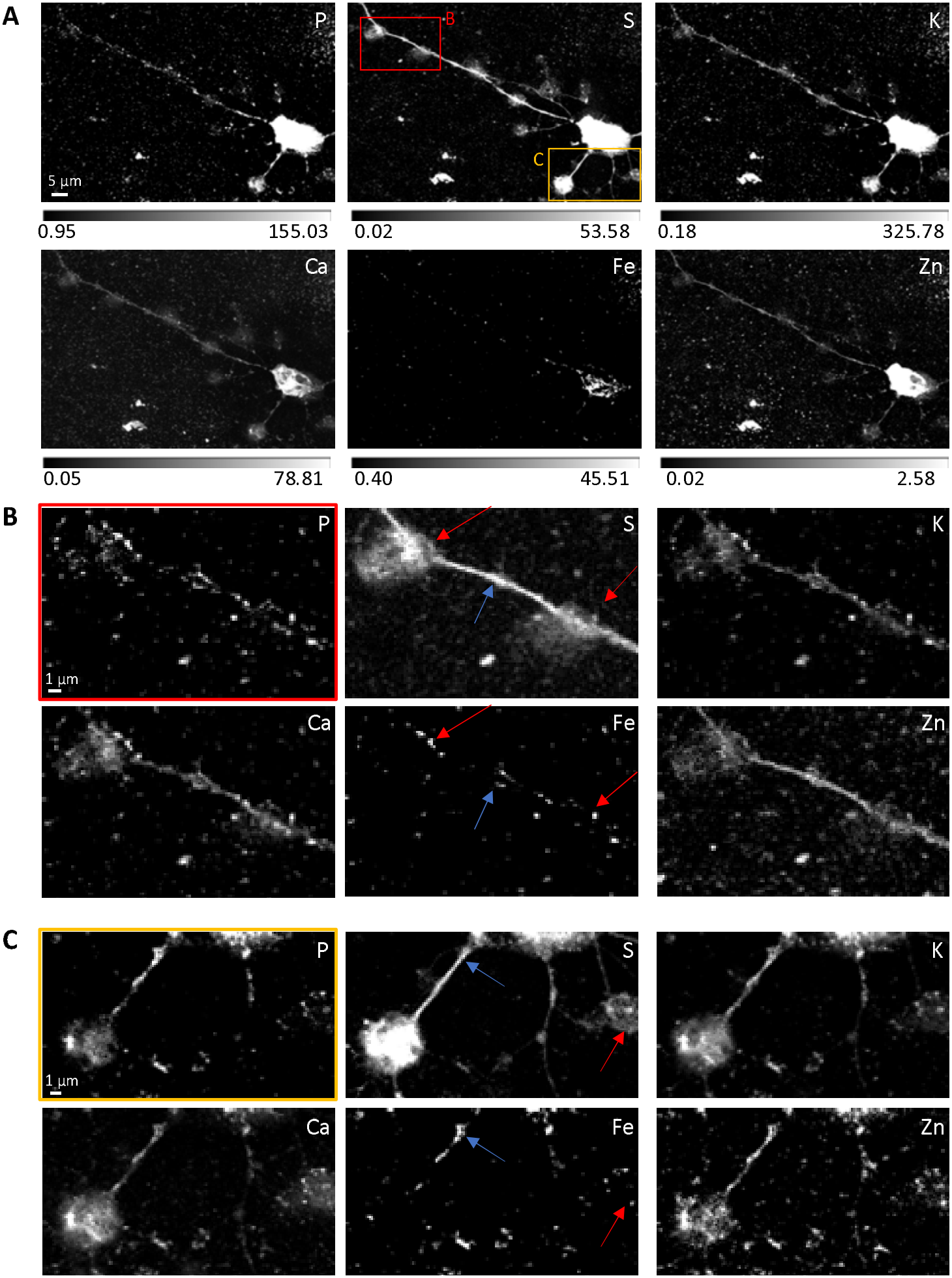
Elemental distribution in a primary rat hippocampal neuron at DIV3, exposed to high Fe (100 µM). (A) SXRF maps of a single neuron showing the distribution of P, S, K, Ca, Fe, and Zn. The red square indicates a zoom in the axonal region and the yellow square in the dendritic region (scan areas of 95 x 60 µm at 200 nm/pixel and 50 ms/pixel integration time). Scale bar: 5 µm. (B) SXRF imaging of the axonal region (red square in A), showing two *en passant* boutons. Fe appears as puncta along the axon (blue arrows) and within *en passant* boutons (red arrows). Scale bar: 1 µm. (C) SXRF imaging of the dendritic region (yellow square in A), showing dendrites and two growth cones. Fe appears as puncta along the dendrites (blue arrows) and within the growth cones (red arrows). Scale bar: 1 µm.

## 4 Discussion

Iron homeostasis in the brain is a finely regulated balance, and both Fe deficiency and excess can have serious consequences for neural health (Sgalleta et al., 2026). Fe is indispensable for neurodevelopment, supporting neurogenesis, myelination, and neurotransmitter synthesis. Early-life Fe deficiency can disrupt neural development and lead to long-lasting cognitive, motor, and behavioural deficits (Fretham et al., 2011; Tran et al., 2013; Basu et al., 2018; Georgieff, 2023). On the other hand, excessive Fe accumulation promotes oxidative stress, ferroptosis, and neuroinflammation (Sgalleta et al., 2026). Notably, as the prevalence of childhood Fe-deficiency anaemia has dropped in most developed countries, concerns have emerged regarding potential adverse effects of excessive early-life Fe exposure, particularly when Fe intake exceeds physiological requirements (Hare et al., 2018). Thus, Fe availability during neurodevelopment must be tightly regulated to meet the metabolic demands of developing neurons while avoiding the detrimental effects of excess. However, how developing neurons handle variations in extracellular Fe availability, and how these variations affect Fe distribution between axonal and dendritic compartments, remains poorly understood. The present study therefore investigated the effects of different extracellular Fe concentrations on the elemental composition of developing axons and dendrites. For this purpose we developed a specific methodology in order to correlate elemental imaging obtained by SXRF to non-denaturant immnuno-fluorescence labelling of the axon to preserve the native distribution of the elements.

### 4.1 Correlative synchrotron X-ray fluorescence and native axonal imaging

An important methodological aspect of this study is the development of an experimental strategy combining extracellular antibody labeling with fluorescence light microscopy (FLM) to identify axonal compartments while preserving native elemental distributions for subsequent quantitative synchrotron SXRF imaging. This approach addresses a major methodological challenge in correlative fluorescence and elemental imaging, namely the need to identify specific neuronal structures without introducing chemical modifications that could alter the endogenous distribution of metals. Conventional immunofluorescence protocols generally involve chemical fixation and permeabilization steps that may induce elemental redistribution or loss, particularly for diffusible elements and weakly bound metal pools (Perrin at al., 2015; Jin et al., 2017). By restricting antibody labeling to extracellularly accessible epitopes, using extracellular Anti-Pan-Neurofascin antibody, axonal identification could be achieved without requiring membrane permeabilization, thereby limiting interference with intracellular elemental content. This strategy is particularly relevant for quantitative SXRF, where preservation of the native elemental composition is essential for obtaining biologically meaningful measurements. Previous studies have demonstrated the potential of correlative fluorescence and SXRF approaches to investigate the spatial relationship between neuronal proteins and essential metals at high resolution (Domart et al., 2020; Ortega et al., 2024; Karpov et al., 2026). The present methodological development extends these approaches by enabling the identification and quantitative comparison of axonal and dendritic elemental composition within the same experimental framework. Importantly, it provides a means of investigating compartment-specific metal distribution while minimizing the potential artefacts associated with conventional intracellular immunolabeling, and could therefore be adapted to other studies requiring the correlation of neuronal morphology and endogenous elemental distributions.

### 4.2 Fe uptake in developing neurons is proportional to Fe availability

Quantitative SXRF analyses revealed a progressive, dose-dependent increase in intracellular Fe in both axons and dendrites of DIV3 and DIV7 neurons in response to increasing extracellular Fe concentrations (Figure 2). Under control conditions, although no Fe was added, the complete NBB27 culture medium contains basal amount of Fe, required for cell metabolism, resulting in axonal and dendritic Fe levels around 0.01 ng/mm^2^. This content raises to 0.1 ng/mm^2^ after 10 µM Fe exposure, and 1 ng/mm^2^ at 100 µM Fe. This finding indicates that developing hippocampal neurons can incorporate additional Fe across the 10 to 100 µM exposure range investigated, consistent with the importance of Fe for neuronal development (Zhang et al., 2026). Fe is involved in neuronal maturation to fulfil higher mitochondrial activity, cytoskeletal remodelling, and synaptogenesis (Gao et al., 2025; Zhang et al., 2026), and particularly in hippocampal neurogenesis (Bastian et al., 2016; Bastian et al., 2019; Tao et al., 2025). Previous studies have demonstrated that Fe deficiency during early hippocampal development impairs mitochondrial function, dendritic arborization and the expression of genes involved in neuronal maturation, highlighting the importance of adequate Fe availability during this period (Bastian et al., 2016; Bastian et al., 2019). Neuronal Fe acquisition involves several complementary pathways, including transferrin receptor (TfR)-mediated uptake and transferrin-independent mechanisms as already observed in primary hippocampal neurons (Ji et al., 2015). The linear dose-dependent relationship that we observed suggests that developing neurons are capturing Fe to meet their metabolic demands proportionally to the extracellular Fe content. However, the absence of an apparent Fe saturation at 100 µM extracellular Fe exposure questions about how Fe homeostasis is regulated in cultured developing neurons. Intracellular Fe levels are normally regulated through the iron regulatory protein/iron-responsive element (IRP/IRE) system, which coordinates Fe uptake, storage and export by modulating the expression of proteins such as TfR1, ferritin and ferroportin (Sgalletta et al., 2026). Consequently, our findings raise an important question regarding the capacity of developing neurons to adapt their intracellular Fe handling to increasing extracellular Fe availability, particularly under conditions of Fe excess. Further investigations are needed to establish why neuronal Fe uptake is high *in vitro* and whether similar mechanisms operate *in vivo*.

At low Fe exposure (10 µM), DIV7 neurons incorporated significantly more Fe than DIV3 neurons in both axons (two-fold; p=0.0184) and dendrites (three-fold; p<0.0001). The higher intracellular Fe levels observed in both axons and dendrites at DIV7 compared with DIV3 suggest that Fe requirements increase as neurons progress towards a more mature phenotype. In a previous study we identified Fe transportation via lysosomes across axonal and dendritic neuronal compartments in mature neurons (Kittilukkana et al., 2025), a mechanism required to transport Fe to synaptic compartments. Furthermore, the higher Fe content measured in dendrites compared with axons suggests that Fe uptake is not uniform across neuronal compartments. Dendrites undergo extensive structural and functional maturation, progressively developing dendritic branches, spines and postsynaptic specializations that support synaptic connectivity and neurotransmission. Our finding indicates a higher Fe metabolic requirement in dendrites necessary for the maturation of the post-synaptic compartments. The increase in dendritic Fe observed between DIV3 and DIV7 may therefore reflect the increasing demand for Fe-dependent metabolic processes during the establishment and maturation of neuronal connectivity.

Interestingly, the higher Fe levels observed in dendrites compared with axons became apparent following supplementation with 10 µM extracellular Fe, whereas no significant difference between these two neuronal compartments was detected under basal culture conditions. This observation suggests that the preferential accumulation of Fe in dendrites may depend, at least in part, on extracellular iron availability and may become more evident when Fe supply increases. Under basal conditions, the mechanisms regulating iron uptake, intracellular storage and distribution may maintain relatively similar Fe levels in axonal and dendritic compartments, potentially prioritizing the maintenance of essential cellular functions rather than supporting additional developmental requirements. In contrast, when extracellular Fe availability increases, differences in the capacity of neuronal compartments to accumulate, retain or utilize Fe may become apparent. Whether this preferential dendritic accumulation results from enhanced iron uptake, differences in intracellular iron trafficking and storage, or increased local utilization remains to be investigated.

Finally, the substantial Fe accumulation observed at 100 µM raises the possibility that excessive Fe may exceed the physiological buffering capacity of developing neurons, increasing the risk of Fe-induced neurotoxicity (Sgalleta et al., 2026). The developmental differences in intracellular Fe content observed between DIV3 and DIV7 neurons are abolished at 100 µM Fe exposure. Further investigations will be necessary to determine whether this loss of developmental differences reflects saturation of Fe homeostatic mechanisms, altered Fe trafficking or early manifestations of Fe-induced neurotoxicity.

### 4.3 Essential elements content increases with neurodevelopment and vary upon Fe exposure

In control conditions, the increase in P, S, and Ca content from DIV3 to DIV7 is consistent with progressive changes in cellular composition and metabolic requirements associated with neuronal development (Carmona et al., 2022) (Figure 3). This increase is particularly marked for Ca (Figure 3D), which is consistent with the profound structural and functional changes accompanying neuronal maturation. Ca plays a central role in neuronal development, acting not only as a key regulator of intracellular signalling but also as an essential mediator of neurite growth, cytoskeletal remodelling, neuronal differentiation and synapse formation (Konur and Ghosh, 2005).

At low Fe exposure (10 µM), increased P, S and Ca levels at DIV7 vs DIV3 persist in axons and dendrites, while appears for K and Zn in dendrites (Figure 3). However, high Fe exposure (100 µM) was associated with a loss of the developmental patterns observed for P, S, K, and Ca. These findings suggest that excessive Fe exposure may alter the normal developmental regulation of elemental composition in neuronal processes. In contrast, Zn content in neuronal processes remained relatively stable during neurodevelopment and was little affected by extracellular Fe levels under the experimental conditions tested (Figure 3E). This finding suggests that Zn homeostasis may be maintained relatively independently of the Fe-dependent changes, and this differential response may reflect tighter regulation of Zn in neurons (Sensi et al., 2009).

Based on the elemental correlation analysis (Figure 4), Fe-element associations in axons and dendrites depended on both, neuronal maturation and Fe exposure. A broader and more consistent pattern of Fe–element correlations was observed in dendrites than in axons, suggesting that Fe distribution is more closely associated to the dendritic elemental environment during development. As previously mentioned, this result may reflect the increasing demand for Fe-metabolic processes during the establishment and maturation of neuronal connectivity. These associations may reflect shared spatial enrichment of Fe and other elements in metabolically or structurally active regions of developing dendrites (Ortega et al., 2022). However, correlations alone do not imply direct biochemical interactions or coordinated regulation.

Low Fe exposure at DIV3, produce a strong positive Fe-element correlation in both axons and dendrites. Whereas at DIV7 they were predominantly retained in dendrites. This suggests that broad Fe–element relationships occur in both compartments early in development, but become more prominent in dendrites at later stages. This may reflect the high metabolic and structural demands associated with axonal and dendritic growth. Fe and other essential elements may be spatially associated with cellular processes involved in neurite extension, cytoskeletal organization, energy metabolism, and membrane development. At later stages of maturation, the predominance of Fe associations in dendrites may reflect the increasing structural and functional complexity of dendritic compartments, and the absence of Fe associations in axon may reflect different role of Fe in mature axonal compartments or that axonal Fe association becomes more spatially restricted during neuronal maturation.

In contrast, high Fe exposure resulted in a more restricted pattern of Fe–element correlations, particularly at DIV7. This altered correlation pattern may indicate changes in the relationship between Fe and other elements under conditions of high Fe availability or disruption of normal elemental homeostasis (Chen et al., 2025). Notably, Fe–Zn was the predominant significant association under high Fe exposure, suggesting that the distribution of these two transition metals may be linked under conditions of elevated Fe availability (Colvin et al., 2015). However, the biological basis of this association remains unclear and cannot be determined from correlation analysis alone.

According to the PCA analysis, PC1 appears to represent the overall multielemental abundance and composition of the neuronal compartments, with particularly strong contributions from P and Zn, rather than being driven by a single element. The distribution of dendritic and axonal points along PC1 therefore indicates differences in their overall multielemental profiles. The broad distribution of dendritic observations along the PC1 axis indicates that dendrites share a common overall elemental profile while exhibiting variation in the relative contributions of individual elements. In contrast, PC2 primarily reflects variation associated with Fe and S, particularly in dendritic regions. The opposing contributions of Fe and S suggest that these elements contribute differently to the variation represented by PC2, such that dendritic regions with relatively higher Fe may exhibit different S-associated elemental profiles. Dendritic observations positioned toward negative PC2 were characterized predominantly by the contribution of Fe, suggesting that these regions may have relatively greater Fe-associated elemental variation.

### 4.4 High spatial distribution of Fe reveals localized Fe-rich structures along axons and dendrites not correlated with other elements

The SXRF elemental maps revealed the spatial organization of Fe and other essential elements in developing primary hippocampal neurons. As observed in Figure 5, at basal Fe levels, Fe was detected as prominent high-intensity puncta (of about 1 µm size) in the soma, while lower-intensity punctate signals were observed along axons and dendrites, superimposed on a diffuse, relatively homogeneous low-intensity Fe distribution throughout the whole cell. A similar Fe punctuated distribution in the soma has previously been reported for primary cortical neurons, using SXRF imaging (Colvin et al., 2015). The diffuse and low intensity Fe puncta distribution in neurites observed in control conditions is similar to previous reports using SXRF imaging on primary dopaminergic neurons (Ducic et al., 2013), and on DIV7 primary hippocampal neurons (Kittilukkana et al., 2025). This result is also similar to TauSTED (stimulated emission depletion) super resolution microscopy imaging of a Fe(II) turn-on fluorescent probes showing a diffuse low intensity Fe signal in the entire cells, with a few Fe(II) puncta of weak fluorescence, in control conditions (Kittilukkana et al., 2024).

Following Fe exposure (10 and 100 µM), Fe was detected has high intensity puncta not only in the soma but also in dendrites, and axons, including *en passant* boutons and growth cones (Figures 6 and 7). These results are consistent with previously published results on Fe distribution in soma and neurites of PC12 differentiated cells and primary dopaminergic neurons (Ortega et al., 2016), in growth cones of DIV3 developing primary hippocampal neurons (Carmona et al., 2022; Ortega et al., 2024), and in post-synaptic compartments of mature hippocampal neurons (Ortega et al., 2022). TauSTED super resolution microscopy imaging of Fe(II) also reported a marked increase in fluorescence intensity in neurites of primary hippocampal neurons exposed to 100 µM Fe (Kittilukkana et al., 2024). The presence of Fe puncta along specialized axons like *en passant* boutons may indicate the association between such localized Fe and pre-synaptic function. Similarly, the presence of Fe puncta in growth cones suggests that Fe is available within these developing structures undergoing active neurite extension and structural remodelling (Carmona et al., 2022). These findings support a model in which Fe organelle handling accompanies neuronal maturation and may undergo spatial organization during neuronal maturation. The punctuated distribution of Fe may reflect its organelle distribution as already observed in lysosomes of cultured hippocampal neurons (Kittilukkana et al., 2025). Fe puncta are not co-localized with other elements such as P, S, K, Ca and Zn, indicating that Fe may be present within specific intracellular structures involving Fe storage, trafficking and utilisation. Finally, the distribution of Fe in axons and dendrites was comparable under the same conditions of iron exposure.

## 5 Conclusion

Using a novel method for correlative SXRF imaging and confocal microscopy with axonal non-denaturant immunofluorescence labelling, we localized and quantified multielement content including P, S, K, Ca, Fe and Zn in axons and dendrites at different stages of neurodevelopment and following Fe exposure. Quantification reveals that Fe content changes are principally related with Fe exposure and some development-associated insights. Developing hippocampal neurons exhibit a linear, dose-dependent capacity to accumulate intracellular Fe across a broad range of extracellular concentrations, reflecting their high metabolic demand for this essential element during maturation. Fe demand increases in axons and dendrites in more mature neurons, and more importantly in dendrites. These results may indicate that dendritic compartments may undergo stronger changes in Fe requirements or handling during neuronal maturation. Interestingly other elements, as P, S, and Ca also exhibited changes between developmental stages across control and low Fe exposure, but not at high Fe exposure. Probably indicating that these elements are required during neuronal maturation, but Fe overload could also disrupt the uptake of these elements. Zn content remained relatively stable across developmental stages, neuronal compartments, and Fe exposure conditions, suggesting that total Zn homeostasis is tightly maintained under the experimental conditions tested. PCA identified Fe as a major contributor to a distinct component of multielemental variation, highlighting Fe-associated heterogeneity within neuronal compartments. Importantly, Fe was more frequently associated with other elements in dendrites, particularly during specific developmental and Fe exposure conditions. This indicates that Fe distribution is integrated with the local elemental environment of developing neuronal processes and that these associations are dependent on both neuronal maturation and Fe availability.

Fe exhibited a punctate distribution, confined to soma regions in control conditions and throughout axons, dendrites and cytoplasm after Fe exposure. Notably, Fe puncta were present in *en passant* boutons and growth cones, two specialized axonal and dendritic structures. Although the present data do not establish the molecular identity or functional role of these Fe-rich structures, their localization within developing neuronal processes supports the need for further investigation of Fe trafficking, storage, and utilization during neurite growth and synaptic development. Overall, these findings provide a foundation for future studies aimed at determining the cellular mechanisms governing neuronal Fe trafficking and how disruption of this spatial regulation may affect neurodevelopment.

## Data Availability Statement

The data that support the findings of this study are available from the corresponding author upon reasonable request.

## Acknowledgments

We would like to thank the Cell Biology Facility (PBC) of Interdisciplinary Institute of Neurosciences (IINS) at the University of Bordeaux, especially Adrien Caralp, and Natacha Retailleau, for general cell biology activity management. We acknowledge the Bordeaux Imaging Center (BIC), a service unit of the CNRS-INSERM and Bordeaux University and a member of the national infrastructure France-BioImaging where the microscopy was performed.

## References

Baringer SL, Simpson IA, Connor JR. Brain iron acquisition: An overview of homeostatic regulation and disease dysregulation. J Neurochem. 2023 Jun;165(5):625–642. doi: 10.1111/jnc.15819.

Bastian TW, von Hohenberg WC, Mickelson DJ, Lanier LM, Georgieff MK. Iron Deficiency Impairs Developing Hippocampal Neuron Gene Expression, Energy Metabolism, and Dendrite Complexity. Dev Neurosci. 2016;38(4):264–276. doi: 10.1159/000448514.

Bastian TW, von Hohenberg WC, Georgieff MK, Lanier LM. Chronic Energy Depletion due to Iron Deficiency Impairs Dendritic Mitochondrial Motility during Hippocampal Neuron Development. J Neurosci. 2019 Jan 30;39(5):802–813. doi: 10.1523/JNEUROSCI.1504-18.2018.

Basu, S., Kumar, D., Anupurba, S., Verma, A., & Kumar, A. (2018). Effect of maternal iron deficiency anemia on fetal neural development. J Perinatol, 38(3), 233–239. 10.1038/s41372-017-0023-5

Bates, D., Mächler, M., Bolker, B., & Walker, S. (2015). Fitting Linear Mixed-Effects Models Using lme4. Journal of Statistical Software, 67(1), 1–48. 10.18637/jss.v067.i01

Bissardon C, Reymond S, Salomé M, André L, Bayat S, Cloetens P, Bohic S (2019). Cell Culture on Silicon Nitride Membranes and Cryopreparation for Synchrotron X-ray Fluorescence Nano-analysis. J Vis Exp. 2019 Dec 10;(154). doi: 10.3791/60461.

Carmona, A., Chen, S., Domart, F., Choquet, D., & Ortega, R. (2022). Imaging the structural organization of chemical elements in growth cones of developing hippocampal neurons. Metallomics, 14(1). 10.1093/mtomcs/mfab073

Chen, L., Shen, Q., Liu, Y., Zhang, Y., Sun, L., Ma, X., Song, N., & Xie, J. (2025). Homeostasis and metabolism of iron and other metal ions in neurodegenerative diseases. Signal Transduct Target Ther, 10(1), 31. 10.1038/s41392-024-02071-0

Colvin, R. A., Lai, B., Holmes, W. R., & Lee, D. (2015). Understanding metal homeostasis in primary cultured neurons. Studies using single neuron subcellular and quantitative metallomics. Metallomics, 7(7), 1111–1123. 10.1039/c5mt00084j

Decelle J, Veronesi G, Gallet B, Stryhanyuk H, Benettoni P, Schmidt M, Tucoulou R, Passarelli M, Bohic S, Clode P, Musat N. Subcellular Chemical Imaging: New Avenues in Cell Biology. Trends Cell Biol. 2020 Mar;30(3):173–188. doi: 10.1016/j.tcb.2019.12.007.

Domart F, Cloetens P, Roudeau S, Carmona A, Verdier E, Choquet D, Ortega R. (2020) Correlating STED and synchrotron XRF nano-imaging unveils cosegregation of metals and cytoskeleton proteins in dendrites. Elife. 2020 Dec 8;9:e62334. doi: 10.7554/eLife.62334.

Dučić T, Barski E, Salome M, Koch JC, Bähr M, Lingor P. X-ray fluorescence analysis of iron and manganese distribution in primary dopaminergic neurons. J Neurochem. 2013 Jan;124(2):250–61. doi: 10.1111/jnc.12073

Fretham SJ, Carlson ES, Georgieff MK. The role of iron in learning and memory. Adv Nutr. 2011 Mar;2(2):112–21. doi: 10.3945/an.110.000190.

Gao Q, Zhou Y, Chen Y, Hu W, Jin W, Zhou C, Yuan H, Li J, Lin Z, Lin W. Role of iron in brain development, aging, and neurodegenerative diseases. Ann Med. 2025 Dec;57(1):2472871. doi: 10.1080/07853890.2025.2472871.

Georgieff, M. K. (2023). The importance of iron deficiency in pregnancy on fetal, neonatal, and infant neurodevelopmental outcomes. Int J Gynaecol Obstet, 162 Suppl 2(Suppl 2), 83–88. 10.1002/ijgo.14951

Hare DJ, Cardoso BR, Szymlek-Gay EA, Biggs BA. Neurological effects of iron supplementation in infancy: finding the balance between health and harm in iron-replete infants. Lancet Child Adolesc Health. 2018 Feb;2(2):144–156. doi: 10.1016/S2352-4642(17)30159-1.

Hect, J. L., Daugherty, A. M., Hermez, K. M., & Thomason, M. E. (2018). Developmental variation in regional brain iron and its relation to cognitive functions in childhood. Dev Cogn Neurosci, 34, 18–26. 10.1016/j.dcn.2018.05.004

Ji C, Kosman DJ. Molecular mechanisms of non-transferrin-bound and transferring-bound iron uptake in primary hippocampal neurons. J Neurochem. 2015 Jun;133(5):668–83. doi: 10.1111/jnc.13040.

Jin Q, Paunesku T, Lai B, Gleber SC, Chen SI, Finney L, Vine D, Vogt S, Woloschak G, Jacobsen C. Preserving elemental content in adherent mammalian cells for analysis by synchrotron-based x-ray fluorescence microscopy. J Microsc. 2017 Jan;265(1):81–93. doi: 10.1111/jmi.12466.

Karpov D, Cuau L, Shishkov R, Gramaccioni C, Dallerba E, Schwehr BJ, Ellison G, Hackett MJ, Plush SE, Massi M, Lerouge F, Cloetens P, Bohic S. Cryo-Correlative Light and X-ray Microscopies: Expanding the Intracellular Chemical Map. ACS Nano. 2026 Mar 10;20(9):7401–7413. doi: 10.1021/acsnano.5c10637.

Kelkoul, I., Munoz, V. P., Ortega, R., & Carmona, A. (2025). Synchrotron-based correlative imaging of metals and proteins in neuronal cells: state of the art and future challenges in neurometallomics. Metallomics, 17(2). 10.1093/mtomcs/mfaf003

Kelkoul, I., Kittilukkana, A., Huarte, L. C. C., Castillo-Michel, H., Salome, M., Roudeau, S., Belzanne, P., Sainlos, M., Pied, N., Fernandez-Monreal, M., Choquet, D., Ortega, R., & Carmona, A. (2026a). Synchrotron XRF Imaging Reveals Manganese Accumulation in the Golgi and Post-Synapses of Neurons and Enhanced Uptake in Astrocytes. Adv Sci (Weinh), 13(34), e20364. 10.1002/advs.202520364

Kelkoul I., Pied N., Fernández-Monreal M., Ortega R., Carmona A. (2026b) Detailed Workflow for Cryo-Correlative Light and Synchrotron X-ray Fluorescence Imaging of Proteins and Metals in Primary Rat Hippocampal Neurons. In: Brain Metallomics, Neuromethods, Chapter 8, Vol. 237, Springer Nature. 10.1007/978-1-0716-5468-2_8

Kittilukkana A, Carmona A, Pilapong C, Ortega R. TauSTED super-resolution imaging of labile iron in primary hippocampal neurons. Metallomics. 2024 Jan 5;16(1):mfad074. doi: 10.1093/mtomcs/mfad074.

Kittilukkana, A., Carmona, A., Normand, L., Gibout, C., Somogyi, A., Pilapong, C., & Ortega, R. (2025). Storage and transport of labile iron is mediated by lysosomes in axons and dendrites of hippocampal neurons. Metallomics, 17(7). 10.1093/mtomcs/mfaf021

Konur S, Ghosh A. Neuron. Calcium signaling and the control of dendritic development. 2005 May 5;46(3):401–5. doi: 10.1016/j.neuron.2005.04.022.

Kuznetsova, A., Brockhoff, P. B., & Christensen, R. H. B. (2017). lmerTest Package: Tests in Linear Mixed Effects Models. Journal of Statistical Software, 82(13), 1–26. 10.18637/jss.v082.i13

Lenth, R., Piaskowski, J. (2026). emmeans: Estimated Marginal Means, aka Least-Squares Means. R package version 2.0.6, https://rvlenth.github.io/emmeans/.

McCann, S., Perapoch Amado, M., & Moore, S. E. (2020). The Role of Iron in Brain Development: A Systematic Review. Nutrients, 12(7). 10.3390/nu12072001

Mendez, D. C., Devgun, K., Carlson, L. H., Mickelson, D. J., Monko, T. R., Reeves, L., Lanier, L. M., Georgieff, M. K., & Bastian, T. W. (2026). Iron Deficiency Impairs Mitochondrial Energetics and Early Axonal Growth and Branching in Developing Hippocampal Neurons. J Nutr, 156(8), 101630. 10.1016/j.tjnut.2026.101630

Ortega R, Carmona A, Roudeau S, Perrin L, Dučić T, Carboni E, Bohic S, Cloetens P, Lingor P. α-Synuclein Over-Expression Induces Increased Iron Accumulation and Redistribution in Iron-Exposed Neurons. Mol Neurobiol. 2016 Apr;53(3):1925–1934. doi: 10.1007/s12035-015-9146-x.

Ortega, R., Roudeau, S., & Carmona, A. (2022). Correlative nano-imaging of metals and proteins in primary neurons by synchrotron X-ray fluorescence and STED super resolution microscopy: Experimental validation. J Neurosci Methods, 381, 109702. 10.1016/j.jneumeth.2022.109702

Ortega, R., Fernandez-Monreal, M., Pied, N., Roudeau, S., Cloetens, P., & Carmona, A. (2024). Native Cryo-Correlative Light and Synchrotron X-ray Fluorescence Imaging of Proteins and Essential Metals in Subcellular Neuronal Compartments. Chem Biomed Imaging, 2(11), 744–754. 10.1021/cbmi.4c00038

Perrin L., Carmona A., Roudeau S., Ortega R. Evaluation of sample preparation methods for single cell quantitative elemental imaging using proton or synchrotron radiation focused beams J. Anal. At. Spectrom. (2015) 30 (12): 2525–2532. 10.1039/c5ja00303b

Schindelin, J., Arganda-Carreras, I., Frise, E., Kaynig, V., Longair, M., Pietzsch, T., Preibisch, S., Rueden, C., Saalfeld, S., Schmid, B., Tinevez, J. Y., White, D. J., Hartenstein, V., Eliceiri, K., Tomancak, P., & Cardona, A. (2012). Fiji: an open-source platform for biological-image analysis. Nat Methods, 9(7), 676–682. 10.1038/nmeth.2019

Sensi, S. L., Paoletti, P., Bush, A. I., & Sekler, I. (2009). Zinc in the physiology and pathology of the CNS. Nat Rev Neurosci, 10(11), 780–791. 10.1038/nrn2734

Sgalleta, B., Agostini, F., & Bisaglia, M. (2026). The Role of Iron in Neuronal Homeostasis: A Double-Edged Sword. Cells, 15, 999. 10.3390/cells15110999

Solé, V.A., Papillon, E., Cotte, M., Walter, Ph., Susini, J. (2007). A multiplatform code for the analysis of energy-dispersive X-ray fluorescence spectra. Spectrochimica Acta Part B, 62, 63–68. 10.1016/j.sab.2006.12.002

Tao L, Teng L, Ge M, Wang Y, Hu C, Chen J, Zhao J, Cheng L, Zhang Z, Qin W, Jia Y, Mi D, Yuan Z, Chen L. Slc22a17 governs postnatal neurogenesis by maintaining the iron homeostasis in hippocampus. Nat Commun. 2025 Dec 15;16(1):11117. doi: 10.1038/s41467-025-66108-w.

Tran PV, Dakoji S, Reise KH, Storey KK, Georgieff MK. Fetal iron deficiency alters the proteome of adult rat hippocampal synaptosomes. Am J Physiol Regul Integr Comp Physiol. 2013 Dec;305(11):R1297–306.

Wang Z, Zeng YN, Yang P, Jin LQ, Xiong WC, Zhu MZ, Zhang JZ, He X, Zhu XH. Axonal iron transport in the brain modulates anxiety-related behaviors. Nat Chem Biol. 2019 Dec;15(12):1214–1222. doi: 10.1038/s41589-019-0371-x.

Zhang, S.; Wang, Z.; Min, J.; Wang, F.; Chen, L. Rewiring brain iron biology: development, plasticity and disease. Element 2026, 1, 6. 10.20517/element.2026.03

